# Tubulin Tails Tether Tau to Microtubules as Its Repeats Detach and Rebind

**DOI:** 10.64898/2026.11.28.769903

**Authors:** Reyhan Metin Akkaya, Mert Golcuk, Fareeda E. Abu-Juam, Ahmet Yildiz, Mert Gur

## Abstract

Microtubules (MTs) are not passive cytoskeletal rails but information-rich α/β-tubulin tracks whose isotype composition and post-translational modifications (the “tubulin code”), together with MT-associated protein (MAP) decoration (the “MAP code”), govern how effectors bind, move, and signal. Their intrinsically disordered C-terminal tails (CTTs) are major carriers of the tubulin code, yet their conformational heterogeneity obscures their regulatory mechanisms in structural studies and static AI-based structure predictions. This problem becomes more acute for MAPs such as tau, whose binding interfaces span multiple αβ-tubulin heterodimers, because helical averaging in cryo-EM attenuates features that do not share the lattice periodicity, obscuring repeat-specific structural detail. Here we combine cryo-EM–anchored modeling, explicit-solvent all-atom molecular dynamics, covariance-based interaction mapping, and adaptive steered molecular dynamics (*in silico* force spectroscopy) to resolve tau–lattice and tau–CTT interactions during bound-state dynamics and forced release. The continuous four-repeat tau MTBD samples distinct bound conformations while retaining repeat-specific lattice anchors. Neighboring CTTs repeatedly cross the solvent-exposed face of tau and generate a dynamic electrostatic interaction field, engaging basic and polar surfaces through transient, multivalent interactions rather than a single fixed interface. During force-induced release, tau detaches through diverse stepwise peeling pathways rather than single-step rupture. CTTs maintain attractive interactions with partially detached tau, including after lattice-tau attractive interactions are lost, and recapture disengaged repeats, providing a mechanism for resisting release and delaying complete escape. These results support a two-layer model in which the ordered tubulin core defines tau’s binding register and the disordered acidic CTT layer provides mechanical resistance and kinetic retention. More broadly, this CTT-resolved framework connects cryo-EM-invisible tail dynamics to the tubulin code and MAP residence on MTs.

## INTRODUCTION

Microtubules (MTs) are polarized cytoskeletal polymers assembled from α/β-tubulin heterodimers and organize intracellular architecture, support long-range transport, and coordinate signaling across the cell.^1–3^ Their surfaces are not passive rails. Instead, MTs present a layered regulatory landscape defined by lattice structural state, tubulin isotype composition and post-translational modifications (PTMs), and decoration by MT-associated proteins (MAPs) that can inhibit, recruit, or potentiate distinct effectors.^4–9^ The latter two layers are often described as the tubulin code and the MAP code.^5,6^ Within the tubulin-code layer, the acidic α- and β-tubulin C-terminal tails (CTTs) are particularly important because they are major sites of PTMs such as detyrosination, polyglutamylation, and polyglycylation, and CTTs project directly into the interaction zone used by motors and MAPs.^6,10–15^ Consistent with this role, CTTs have long been termed E-hooks: they are flexible, intrinsically disordered acidic extensions enriched in glutamate and aspartate residues that can engage basic surfaces on MT effectors.^11^

CTTs also pose a central mechanistic paradox. Altering, shortening, or removing them can strongly change MT binding, diffusion, force production, and processivity for multiple classes of effectors, such as kinesin-1, kinesin-3/KIF1A, cytoplasmic dynein, and tau.^11,14–19^ Yet the CTTs themselves are conformationally heterogeneous and therefore largely invisible in cryo-EM reconstructions, despite cryo-EM being the leading experimental route to near-atomic visualization of MT–effector complexes.^15,20^ The unresolved issue is therefore not whether the tails matter, but how a dynamic acidic layer can exert strong kinetic control without appearing as a stable structural epitope. That question becomes even more difficult for MT-associated proteins (MAPs) whose binding interfaces extend beyond a single αβ-tubulin heterodimer, because helical averaging in cryo-EM attenuates features that do not share the α/β-tubulin lattice periodicity, leaving substantial portions of these extended MAP–MT binding interfaces unresolved (Fig. 1A).^21,22^

**Figure 1.**
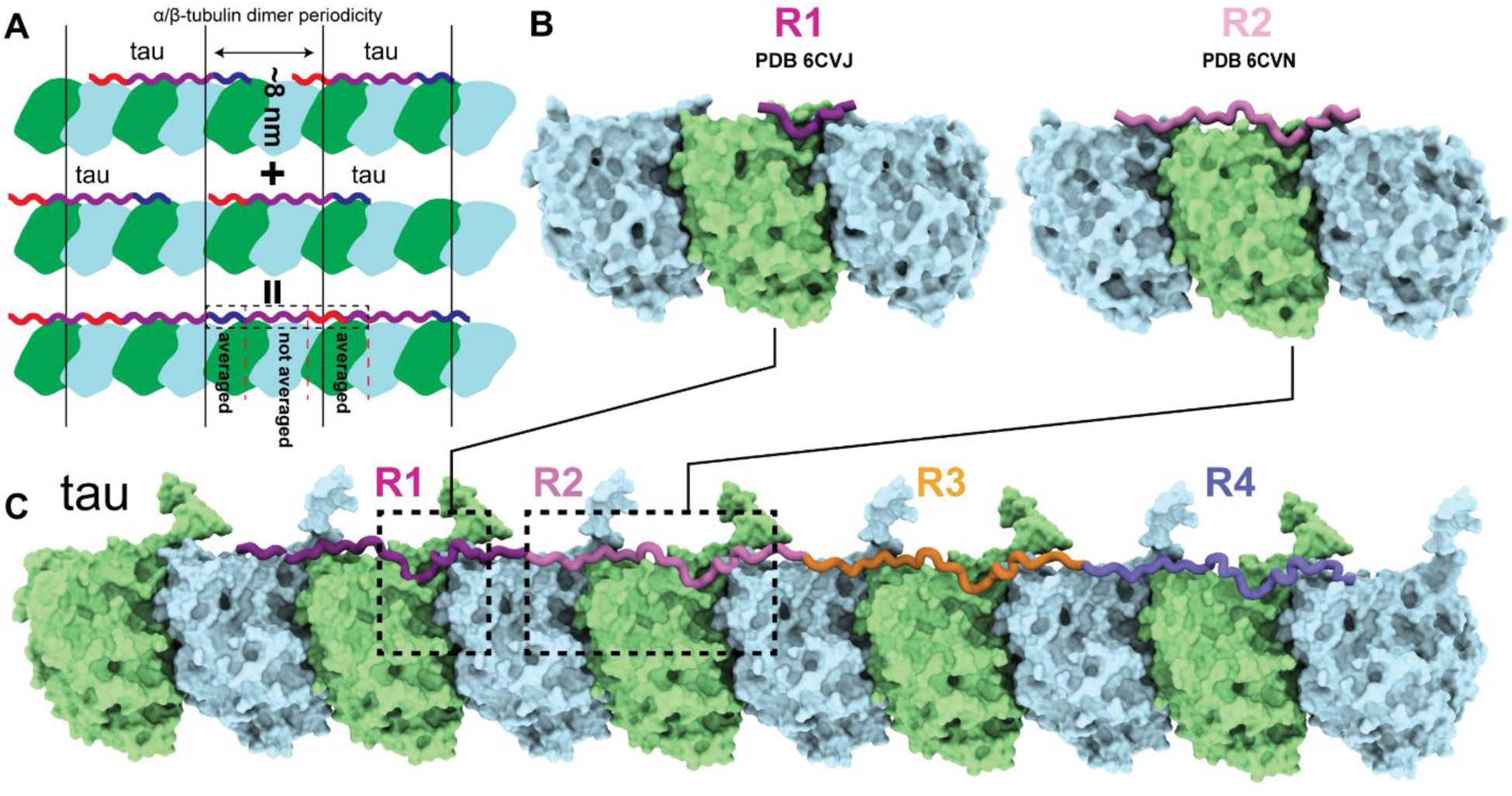
Cryo-EM-anchored model of the four-repeat tau MTBD on the MT lattice. **(A)** Schematic of helical averaging over the α/β-tubulin dimer repeat, which attenuates features extending beyond that periodicity. **(B)** Experimentally resolved R1 and R2 structures used as templates. **(C)** Continuous R1–R4 model anchored to structures 6CVJ and 6CVN and including explicit tubulin CTTs. Dashed boxes mark the regions anchored by the templates in B.

Tau is an ideal system in which to address this problem. Tau is a neuron-enriched MAP that stabilizes MTs, regulates axonal transport, modulates motor access, and is centrally implicated in Alzheimer’s disease and related tauopathies.^3,13,23–25^ The four-repeat form of its MT-binding domain (MTBD) contains four imperfect pseudorepeats, R1–R4, that bind the lattice in an extended, multivalent manner rather than through one compact rigid interface (Fig.1C).^13,21–26^ Single-molecule experiments showed that removing tubulin CTTs reduces tau binding and diffusion, directly linking the tails to its dynamic MT association.^27^ Cryo-EM studies have defined canonical repeat-level binding for R1 and R2 (PDB IDs 6CVJ and 6CVN, respectively; Fig. 1B), but much of the MTBD and essentially all CTTs remain unresolved in lattice-bound reconstructions.^21,22,26^ Earlier atomistic ensembles have extended this structural description and characterized tau–CTT contacts.^26,28^ How the full four-repeat tau MTBD and the dynamic tail layer cooperate to recruit and retain tau on the lattice, and resists release under load particularly as individual repeats detach and re-engage, remains unresolved.

Here we address that gap using a cryo-EM-anchored, CTT-explicit all-atom model of the continuous four-repeat tau MTBD (R242–G367) bound to two adjacent MT protofilaments. This system accommodates the complete R1–R4 footprint together with neighboring α- and β-tubulin tails. Rather than treating this model as a static structural prediction, we used explicit-solvent all-atom molecular dynamics (MD) simulations as a physics-based, time-resolved test in which atomic coordinates evolve according to Newtonian dynamics under an empirical force field. We combine equilibrium explicit-solvent MD simulations,^29,30^ correlated-motion-guided interaction mapping, ^31,32^, energy surface based clustering,^33^ and adaptive steered MD (SMD) as in silico force spectroscopy^32^ to resolve both persistent lattice interactions and transient tail-mediated interactions during bound-state dynamics and force-induced release. We compare tau pull-off with N-end and C-end unzipping, dynamically reselecting the steered residues so that direct loading follows the portions of tau that remain associated with the lattice or CTTs. We then used unbiased MD simulations with CTTs retained or removed to test lattice-contact recovery after force removal.

The results show that the MTBD samples distinct bound conformations while retaining repeat-specific lattice anchors. Neighboring tubulin CTTs repeatedly cross the solvent-exposed face of tau and form a dynamic, multivalent interaction field. During force-induced release, tau detaches by serial peeling through diverse repeat-release pathways rather than single-step rupture. CTTs remain engaged with partially detached segments, can retain attractive interactions after lattice engagement is lost, and recapture disengaged repeats, providing a mechanism for delaying complete escape from the MT. Together, these findings support a two-layer model in which the ordered tubulin core defines tau’s binding register, while the disordered acidic tail layer contributes to mechanical resistance and kinetic retention through changing interactions. This mechanism connects the chemistry and motion of cryo-EM-invisible tubulin tails to tau retention and release, providing an atomistic framework for understanding how the tubulin code can regulate MAP association without forming a single stable recognition interface.

## RESULTS

### A CTT-explicit model of the four-repeat tau footprint on the MT lattice

We constructed a continuous all-atom model of the four-repeat tau microtubule-binding domain (MTBD; residues 242–367) bound to a microtubule (MT) lattice segment (Fig. 1C). Cryo-EM structures of R1 and R2 provided the initial lattice-register anchors;^21^ unresolved linkers were connected into a continuous chain, and R3 and R4 were modeled using R2 as a template. We included the unresolved α- and β-tubulin C-terminal tails (CTTs) explicitly, allowing the entire R1–R4 chain and the neighboring tails to evolve together during explicit-solvent molecular dynamics (MD) simulations.

Earlier atomistic models represented extended tau constructs on a single protofilament containing seven αβ-tubulin heterodimers (14 tubulin subunits).^26,28^ A cryo-EM-restrained metainference ensemble included residues S202–K395 (194 residues), encompassing R1–R4 and adjacent regions.^26^ Subsequent MD simulations included residues T169–G367 (199 residues), extending into the proline-rich region, and characterized interactions with individual tubulin tails.^26^

Our model contains two adjacent protofilaments, each comprising 5 αβ-tubulin heterodimers, for a total of 10 dimers (20 tubulin subunits). It therefore provides a broader lattice with more tubulin overall than the earlier single-protofilament models, while each protofilament is shorter (5 versus seven dimers). The solvated system contains approximately 1.44 million atoms. Five independent 1-μs simulations provided 5 μs of sampling of tau and the explicit CTTs, allowing us to examine alternative bound conformations and repeat-dependent positional fluctuations in the presence of a neighboring protofilament.

### The bound MTBD samples distinct conformations with greater R4 mobility

The extended tau footprint accommodated substantial conformational variation. To characterize conformational states of MT-bound tau, we aligned all conformations to a common reference using the two adjacent protofilaments, allowing us to compare tau positions and structural dynamics relative to the MT lattice. Principal component analysis (PCA) was then performed on the protofilament aligned tau coordinates. Pooled trajectories were projected onto the first two principal components, and a free-energy surface was constructed from the projected distribution.^34^ Using our recent gradient-flow clustering method,^33^ we identified four populated regions labeled S1–S4 (Fig. 2A). Their representative structures retained the extended R1–R4 arrangement while differing in the conformations adopted by individual repeats, with large variation in R1 and R4 (Fig. 2B). To quantify structural differences among the representative conformations of S1–S4, we calculated root-mean-square deviations (RMSDs), which ranged from 6.2-12.4 for R1 and from 10.3-32.2 for R4, describing conformational differences between the sampled binding states.

**Figure 2.**
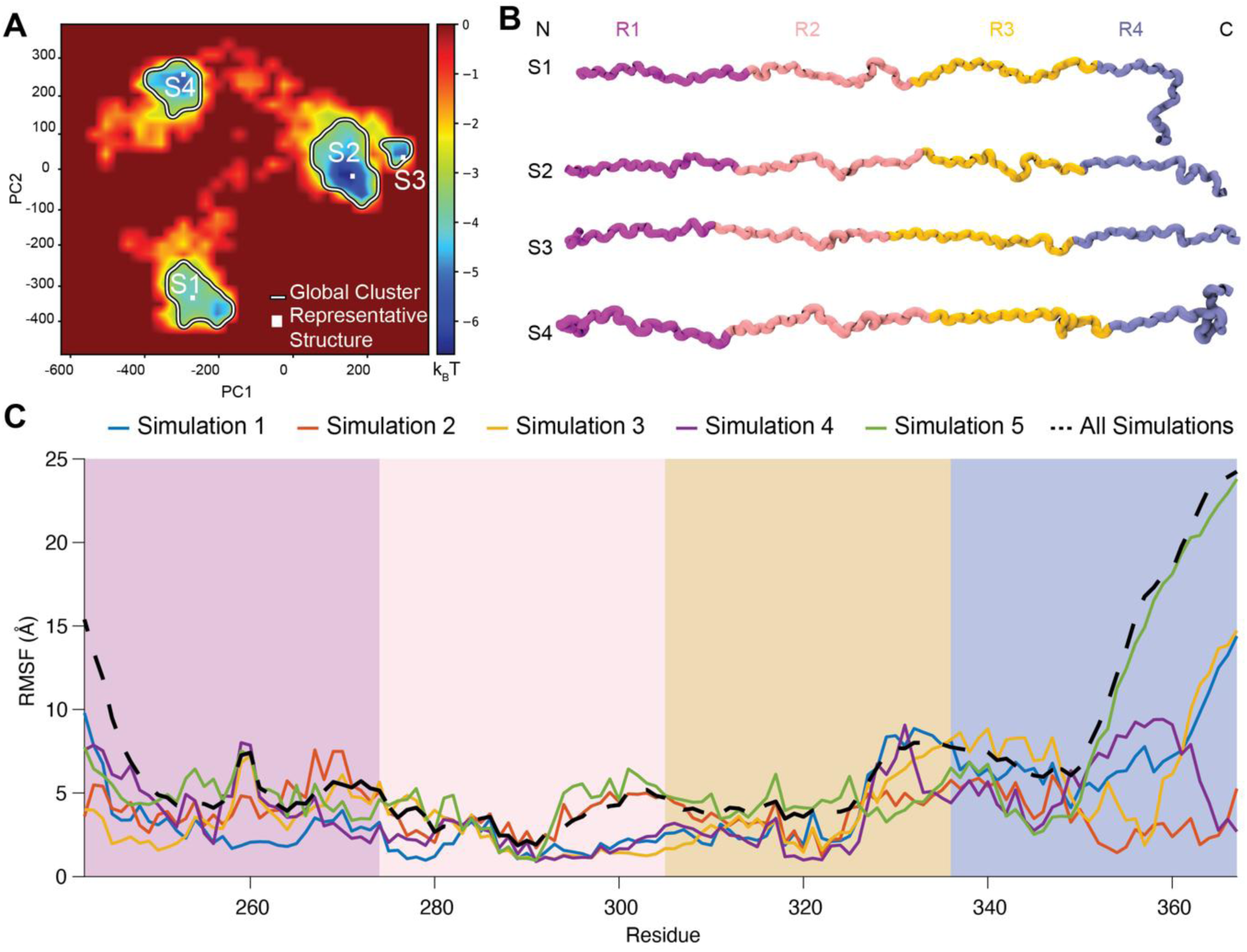
Bound tau conformations and basin dynamics. **(A)** Smoothed free-energy surface in PC1-PC2 space; colored markers identify the S1-S4 representatives. **(B)** Representative structures shown in a common orientation and at the same scale, with the N terminus on the left and C on the right. S1-S4 labels indicate their order along the chain and individual basins. Basins were identified using FELT gradient-flow clustering^33^ of the PC1–PC2 landscape, followed by merging of adjacent regions based on boundary intensity. Outlines show smoothed boundaries of the resulting basin masks. Each basins representative conformation is the trajectory frame closest in RMSD to its average structure, excluding transition-state boundary frames. Outlines delineate the resulting basins, with labels positioned at their free-energy minima **(C)** Residue-resolved RMSF profiles for the concatenated trajectory (black dashed curve) and individual simulations. RMSF was calculated from residue centers of geometry. Shading identifies the full repeats, colored as in B.

Furthermore, we examined the structural dynamics of individual repeats using residue-resolved root-mean-square fluctuation (RMSF) profiles (Fig. 2C). Prior to clustering and calculating RMSF for the concatenated trajectory, R4 had the highest full-repeat mean RMSF (7.02 ± 2.61 Å), followed by R1 (4.22 ± 0.74 Å), R3 (3.83 ± 0.41 Å) and R2 (2.73 ± 0.93 Å). The structural heterogeneity of MT-bound tau is accompanied by greater mobility in the regions showing the largest structural variation. Basin specific RMSD analysis showed considerable drops in especially R4 and R1 RMSF, indicating that while these repeats are dynamic, this dynamic nature is associated with sampling various bound states. Together, these observations indicate that R4 is highly dynamic while still sampling distinguishable bound conformations.

### Tau-lattice interactions vary across bound conformations

The four-repeat tau MTBD formed distinct attractive and unfavorable interaction patterns in the four bound conformations. The number of unfavorable lattice pairs varied most across bound conformations in R4, followed by R3 and R1, whereas attractive-pair counts varied most in R1. R2 showed the least variation in both attractive and unfavorable interaction counts. We identified these interactions using our correlated-motion-guided detection method^31^ (Fig. 3A, B). The method uses correlated and anticorrelated motions of spatially proximate residues to identify candidate attractive (stabilizing binding) and repulsive (destabilizing binding) contacts, respectively, which are then classified using chemical and geometric criteria. By incorporating dynamic information, this approach enables efficient identification of hydrophobic and repulsive interactions that can be difficult to distinguish using geometric criteria alone. Covariance and interaction identification were performed separately for the frames assigned to each basin. The basin-resolved comparisons evaluated salt bridges, hydrogen bonds and hydrophobic contacts as attractive interactions, and same-charge and polarity-mismatch pairs as unfavorable interactions. Our initial repeat-level comparison focused on the structured lattice, excluding CTT pairs, and included pairs with occupancies >50% within each basin.

**Figure 3.**
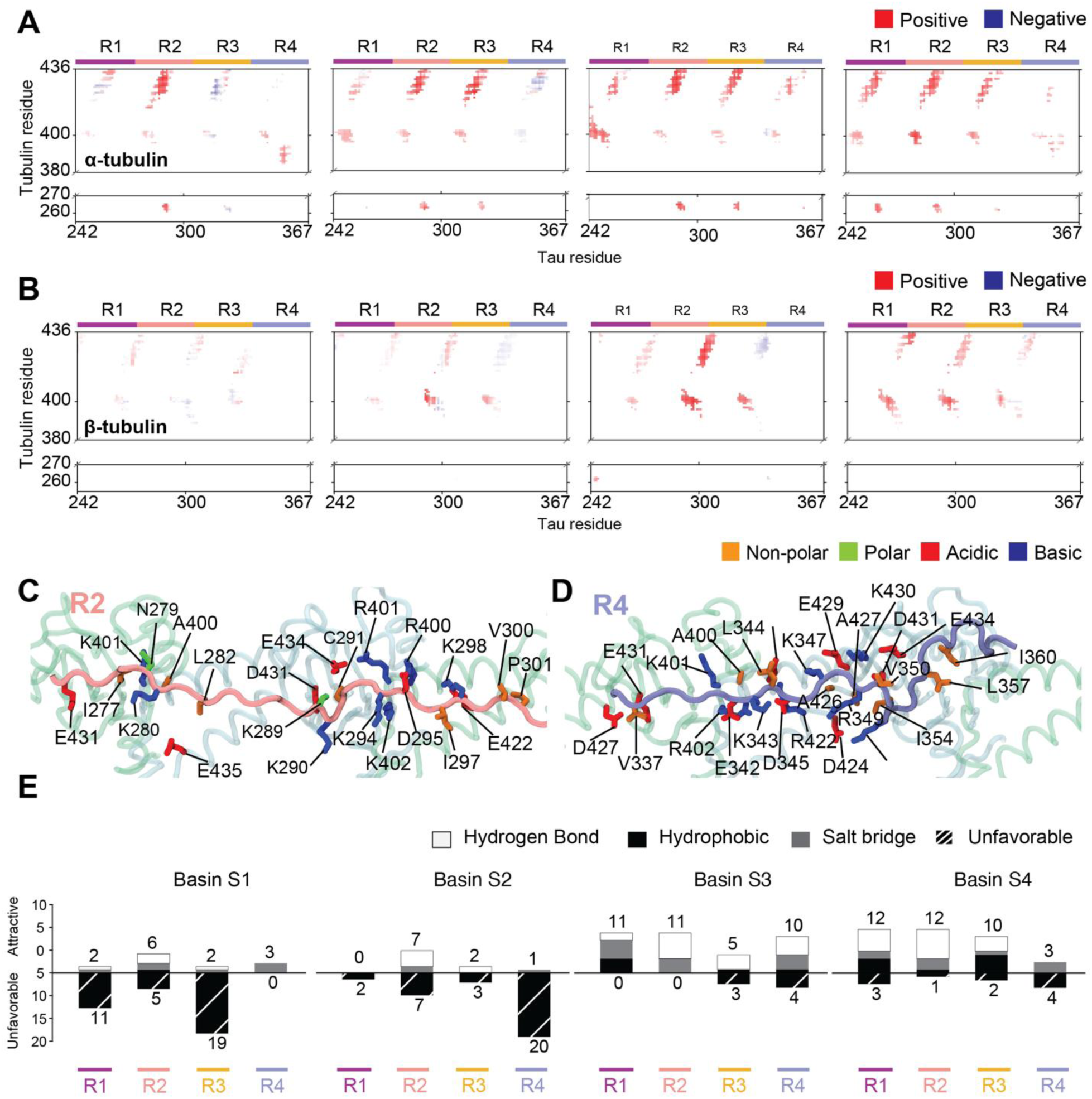
State-dependent tau–lattice interactions. **(A, B)** Close-contact covariance maps for the α- and β-tubulin lattice in S1–S4, displayed through 436. Red and blue indicate positive and negative covariance. The tubulin-residue axes are broken between residues 270 and 380. **(C, D)** Illustrative R2 and R4 lattice interfaces, with tau salmon and periwinkle, respectively. α- and β-tubulin are pale green and pale blue; side chains are colored by residue chemistry. Snapshots are taken from the S2 representative conformation. **(E)** Numbers of lattice pairs with >50% occupancy in each basin, using full repeats including linkers. Hydrophobic contacts, hydrogen bonds and salt bridges (favorable interacting pairs) are shown above zero; unfavorable pairs below zero.

R2 retained attractive lattice pairs above the occupancy threshold in every basin, with several anchors recurring across conformations (Fig. 3E). For example, the K294–α-tubulin E434 salt bridge had occupancies of 81.8%, 98.3% and 98.6% in basins S2, S3 and S4, respectively. The K290–α-tubulin D424 salt bridge also exceeded 80% occupancy in S1, S3 and S4 basins. Hydrophobic contacts contributed to R2 anchoring through L284–α-tubulin A426 in S1 (51.2%), and L282–α-tubulin F418 in basin S4 (66.1%). The V287–α-tubulin A427 hydrophobic pair recurred across all four conformations, although its occupancies (32.9–49.3%) were below the threshold used for the pair-count comparison. The distribution of attractive anchors nevertheless varied with the bound conformation. R1 and R2 each formed 11 attractive interactions in S3 and 12 in S4, with four hydrophobic contacts contributing to the R1 total in each basin. R3 formed 10 attractive interactions in S4, including five hydrophobic contacts. The only attractive lattice pairs above 50% occupancy in all four basins were the hydrogen bonds between R2 SKCGS residues S289, K290 and C291 and α-tubulin D431 (68.7–100% occupancy). Equivalent SKXGS positions in R1 (S258 and K259, S4) and R3 (S320 in S2 and S3 and C322 in S2) also formed hydrogen bonds with α-tubulin D431 above 50% occupancy, whereas no R4 SKXGS residue met that threshold. These patterns show that different repeats contribute attractive lattice anchors in different bound conformations, while R2 remains comparatively constrained in the RMSF profiles (Fig. 2C).

R4 formed attractive lattice pairs above 50% occupancy in every basin, ranging from one in S2 to ten in S3 (Fig. 3E). The accompanying unfavorable pattern also depended on conformation: S1 contained three attractive and no unfavorable R4 pairs above the threshold, whereas S2 contained one attractive and 20 unfavorable pairs, such as the same-charge D345–α-tubulin D396 pair (78.1%). S3 and S4 each contained four unfavorable R4 pairs. In contrast to R2, no attractive R4 lattice pair persisted above 50% occupancy in more than two basins; only the E342–α-tubulin R402 salt bridge recurred (S1 and S3). K353 remained engaged in three basins but switched partners through salt-bridging α-tubulin E433 and E429 in S1 (86.8% and 65.4%) and D392 and D396 in S4 (95.3% and 63.7%), whereas its retained S2 pairs with α-tubulin A426 and A427 were unfavorable (64.3% and 63.3%). S3 instead engaged β-tubulin through the C-terminal end of R4: residues L357–H362 formed seven of the ten attractive R4 pairs in that basin, including salt bridges and hydrogen bonds with β-tubulin R400, R401, E422, and N426 (53.9–99.4%). Thus, R4 sustains attractive lattice engagement through basin-specific rather than recurrent anchors, consistent with its greater positional variability, rather than presenting a uniformly unfavorable interface.

Earlier cryo-EM-restrained all-atom MD ensembles of tau S202–K395 quantified ensemble-averaged contact counts and illustrated favorable R4 contacts involving E342, V350 and K353 in representative structures from the most populated regional clusters.^26^ Explicit-solvent all-atom MD simulations of tau T169–G367 also reported persistent R4 SKXGS-region contacts with tubulin using a 5 Å heavy-atom criterion.^28^ Although geometric proximity alone does not establish that a contact represents a molecular interaction or identify its type, the persistence of these contacts supports molecular engagement. These studies support the R4 lattice engagement identified here: we also detected the E342–α-tubulin R402 salt bridge in S1 and S3 (79.4% and 69.3% occupancy, respectively) and attractive K353 salt bridges within the SKXGS region in S1 and S4.^26,28^ The latter study’s contact map also includes a persistent contact at K353–α-tubulin A427, which our analysis classifies as unfavorable polarity-mismatch pair (i.e. repulsive interaction) in S2 (63.3% occupancy).^28^ The V350–α-tubulin A427 hydrophobic interaction was identified only in S3, with 22.6% occupancy, below our >50% threshold. It was not identified as a hydrophobic interaction in the other three basins. However, using the latter study’s 5 Å heavy-atom geometric proximity criterion, V350–A427 had a geometric contact frequency of 95.9% within S3 and 28.7% across the concatenated trajectories. On the lattice, the aggregation-prone PHF6* (²⁷⁵VQIINK²⁸⁰, R2) and PHF6 (³⁰⁶VQIVYK³¹¹, R3) motifs converged on a shared α-tubulin patch spanning Y399–K401, adjacent to the R402 and E414/E415 partners reported for these motifs by Brotzakis et al.^26^ In S4, PHF6* residues N279 and K280 formed near-continuous hydrogen bonds with α-tubulin K401 and A400 (99.9% and 99.2% occupancy, respectively; the latter backbone–backbone), and PHF6 residue Y310 formed hydrophobic contacts with α-tubulin Y399 and A400 (71.0% and 63.7%).

These comparisons also illustrate the added value of chemical interaction analysis over geometric contact analysis: it distinguishes attractive from unfavorable interactions and quantifies how frequently these interactions occur, rather than how frequently the residues are geometrically close.

### Individual tubulin CTTs bridge lattice-bound tau

Alongside tau’s contacts with the structured lattice, neighboring tubulin CTTs repeatedly crossed bound tau and formed attractive interactions that contribute to its binding stability (Fig. 4). We define CTT bridging as the extension of an α- or β-tubulin tail across the solvent-exposed face of tau. We defined the bridging criterion as the terminal C_α_ atom (α-tubulin residue 451 or β-tubulin residue 455), lying beyond a reference tau axis and within the width of the tubulin; this was tracked using VMD.^35^ We tracked individual CTTs throughout the analysis and quantified bridging as the fraction of sampled frames in which each tail met the crossing criterion.

**Figure 4.**
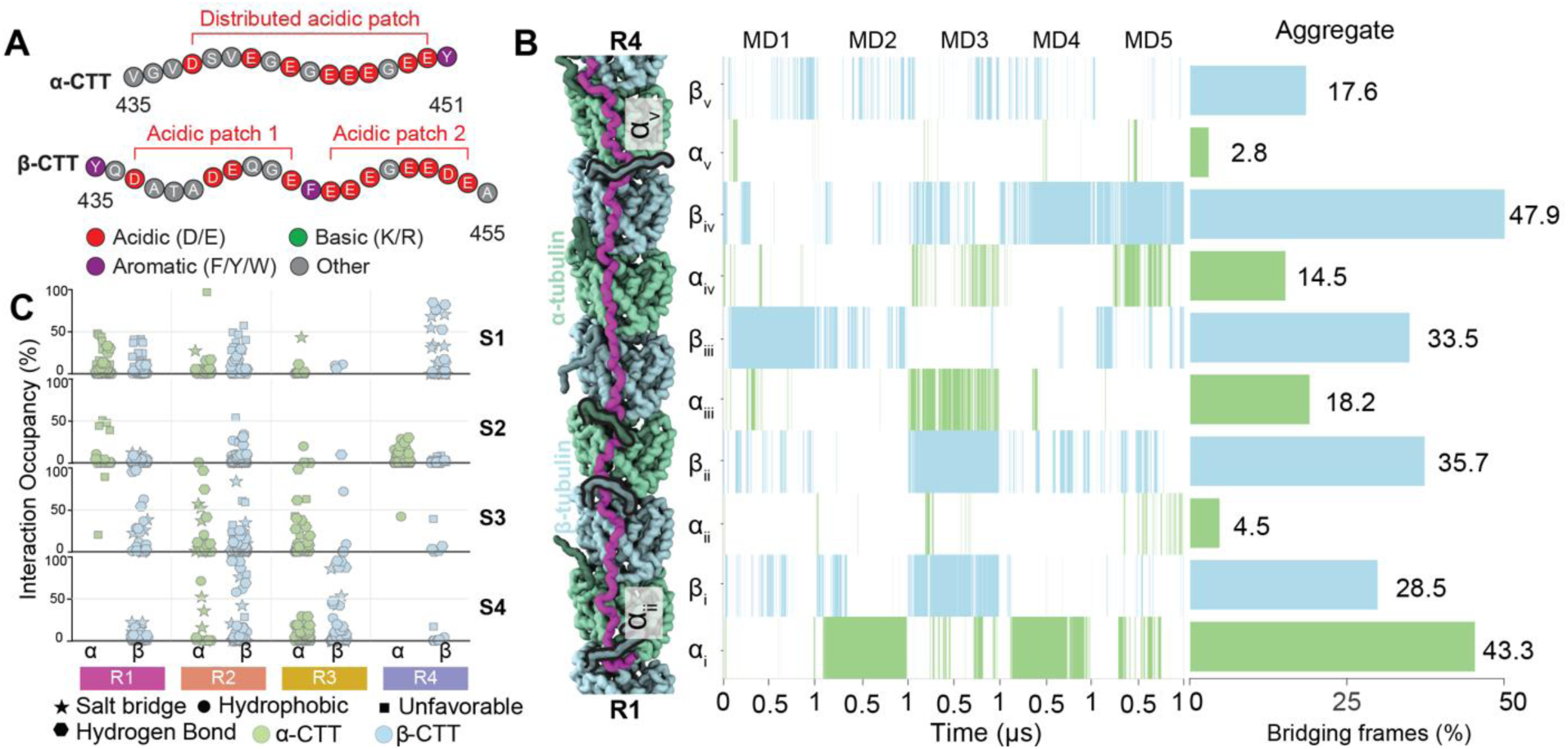
Tubulin CTT chemistry, bridging and tau–CTT interactions. **(A)** α- and β-CTT sequences (α435-451 and b435-455) colored by residue chemistry, with acidic regions bracketed. **(B)** Tau–lattice snapshot, individual-tail crossing histories and pooled bridging fractions. Tau is magenta; α- and β-tubulin are green and blue. R1 – R4 are shown from bottom to top. Roman subscripts identify parent heterodimers (i–v); histories and bars share the same tail rows. **(C)** Occupancies of all classified tau–CTT pairs within basins S1–S4, grouped by full repeat including linkers. Stars, hexagons, circles and squares identify salt bridges, hydrogen bonds, hydrophobic and unfavorable pairs, respectively; green and blue identify α- and β-CTTs. Points are jittered horizontally.

The CTTs sampled a broad range of conformations around different tau repeats and linker segments. Multiple neighboring CTTs contacted tau, and individual tails had several residue partners (Fig. 4C). More than one CTT could cross tau at the same time (Fig. 4B). Together, these observations show that the tail interface is multivalent and dynamic.

We labeled α- and β-CTTs by heterodimer position (i–v) along the tau-bound protofilament, starting with α_i_ and β_i_ near R1. All ten CTTs crossed tau, with β-CTTs crossing more frequently than their α-CTT partners in four of the five dimers (Fig. 4B). Across β-CTTs, bridging fractions ranged from 17.6% to 47.9% of sampled frames, with the highest fraction for β_iv_ near R4. Among α-CTTs, substantially (43.3%) α_i_ near R1 crossed in 43.3% of frames, compared with 2.8–18.2% for the other four tails. The generally higher β-CTT bridging fractions may reflect their greater length and reach relative to α-CTTs.

CTT–tau interaction patterns also depended on the bound conformation (Fig. 4C). This comparison included salt bridges, hydrogen bonds, and hydrophobic contacts. Above 50% occupancy, attractive CTT pairs involved R4 in S1, R1-R3 in S3, and R2 and R3 in S4. No attractive CTT pair exceeded this threshold in S2. Examples included the R349–β_iv_ E452 and K347–β_iv_ E447 salt bridges in S1 (71.2% and 68.9%, respectively), the K321-b_iii_ E452 salt bridge in S4 (86.5%) and the I297–α_iii_ V440 hydrophobic contact in S4 (71.3%). Including moderately occupied pairs (>14% and ≤50%) added 21, 16, 23 and 27 attractive pairs in S1–S4, respectively. At the >14% cutoff, attractive CTT pairs involved all four repeats in S1–S3 and R1–R3 in S4 (Fig. 4C). At the >14% cutoff, R2 formed attractive CTT pairs in every basin, while the expanded network also included R3 in S1, R1 in S4 and R4 in S2 (Fig. 4C). These occupancies identify which attractive interactions between CTTs and tau recur in each bound conformation and complement the pooled crossing fractions.

Earlier cryo-EM-restrained MD ensembles showed β-CTT contacts in the weakly interacting regions of R1–R4 and illustrated the I360–α-tubulin V440 hydrophobic contact in a representative R4 structure.^26^ We identified the same hydrophobic pair in S2 at 17.9% occupancy. A 5 Å heavy-atom contact map from explicit-solvent MD simulations showed contacts of R2 I297 and R3 L325 with α-tubulin V440 and of R2 K298 with α-tubulin E445.^28^ In our analysis, the two V440 pairs were hydrophobic in S4 (71.3% occupancy for I297–α_iii_ V440 and 18.9% for L325–αiv V440), and K298–αiii E445 formed a salt bridge in S3 (37.5% occupancy). Mean geometric contact counts likewise showed broad CTT engagement across all four repeats in our simulations. Within the β-tubulin CTTs, persistent engagement (>50% occupancy) of the aforementioned VQI(IN/VY)K motifs^26^ was basin-specific. In S4, VQIINK residues V275, I277, and I278 formed hydrophobic contacts with β_ii_-CTT A438 (96.3%, 94.0%, and 58.1%, respectively), with V275 also contacting Y435 (61.5%); I277 and I278 hydrogen-bonded with T439 via the tau backbone (95.1% and 94.8%), and N279 hydrogen-bonded with D441 and A440 (86.8% and 69.0%). VQIVYK formed a single persistent CTT contact, V306–Y435, in S3 (71.9%). Brotzakis et al. attributed β-CTT engagement of these motifs largely to lysine-mediated electrostatics (K280/K281 and K311 with the β-tubulin C-terminal region).^26^ We observed this engagement for K281, immediately C-terminal to VQIINK, which formed persistent salt bridges with the β_ii_-CTT in S3 (E451, 84.4%) and S4 (E442, 76.8%), whereas the motif lysines K280 and K311 remained below 50% occupancy. Persistent CTT engagement thus combined K281 electrostatics with hydrophobic and hydrogen-bond contacts at the motifs’ N-terminal residues (V275–N279), which reached the highest occupancies, again highlighting the value of interaction-specific analysis.

Neighboring CTTs formed attractive contacts with tau and could obstruct its escape by crossing its exposed face (Fig. 4). On the structured lattice, R2 reused anchors across bound conformations, while the other repeats contributed different contacts from state to state (Figs. 2 and 3). Together, these observations suggest a caging model in which CTTs help keep tau near the MT surface as its lattice contacts rearrange.

### Adaptive in silico force spectroscopy follows tau release

We next examined how tau loses its lattice and CTT interactions during forced release using SMD as an in silico force-spectroscopy approach.^32,36^ We compared pull-off, in which force was applied simultaneously to the C_α_ atoms of all eligible bound tau residues, with N-end and C-end unzipping, which targeted the C_α_ atoms of the five bound residues nearest the selected terminal end. Essentially, N-end and C-end unzipping starts with the five residues at the N- and C-termini. Force was applied normal to the tau–MT interface. Crucially, the steered residues were dynamically reselected as unbinding progressed. Eligibility included tau associated with either the structured lattice or CTTs, so loss of direct lattice engagement alone did not exclude a residue from steering. This adaptive loading was intended to limit artificial alignment and stretching of released segments and the associated transmission of tension to the remaining interface, while allowing segments released from both interfaces to rearrange and potentially re-engage. Pull-off used a pulling speed of 1 Å/ns, whereas N-end and C-end unzipping used 5 Å/ns to cover the greater total pulling distance required for terminal peeling. The analysis included ten pull-off, five N-end and four C-end unzipping trajectories.

We followed attractive-interaction histories for hydrogen bonds, salt bridges, electrostatic interactions and hydrophobic interactions. For analysis, a repeat was considered engaged when at least one attractive interaction was present in ≥50% of the 100 recorded conformations in the preceding 5 ns. Initial loss was the first transition below this threshold, whereas final disengagement was the last transition below it after subsequent re-engagements. This distinction separates initial release from later recapture. We applied this criterion to each tau repeat and to the full tau MTBD, counting attractive interactions with either the tubulin lattice or the CTTs toward whole-MT engagement. Final disengagement of the full MTBD defined the endpoint for the pulling-work comparison.

Pull-off trajectory 1 shows how tau dissociates from the MT in stages (Fig. 5). K1–K4 mark changes in slope in the cumulative pulling-work profile. At the fixed pulling speed used here, a steeper slope indicates greater mechanical resistance. Changes in slope can accompany interaction loss, re-engagement, or redistribution of the applied load. At K1, all four repeats still formed attractive interactions with the MT, with R1 interacting through CTTs alone. By K2, only R2 and R3 retained attractive MT interactions. At K3, only R2 interacted attractively with the lattice, and both R2 and R3 interacted with CTTs. R3 subsequently regained attractive lattice interactions before its final disengagement. At K4, no attractive lattice interactions were detected, and R3 still interacted with CTTs. The corresponding structures show successive segments of tau lifting away from the MT surface (Fig. 5B). Final sustained lattice disengagement occurred at 73.25 ns, and final CTT disengagement followed nearly 41 ns later, at 114.20 ns.

**Figure 5.**
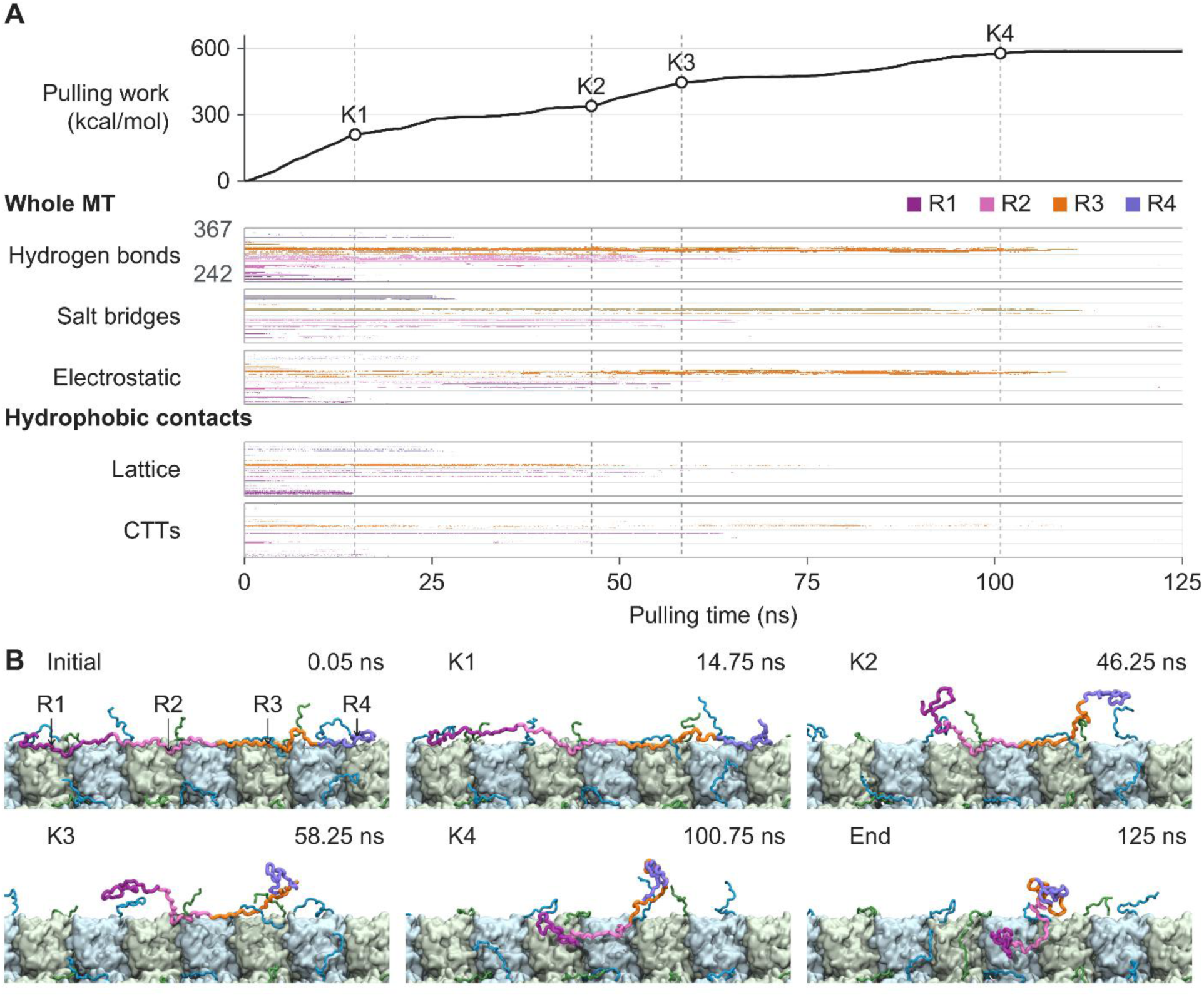
Tau dissociates from the MT in stages during adaptive pull-off. **(A)** Pulling work and residue-resolved interaction histories for pull-off trajectory 1. Circles mark changes in work slope (K1–K4). The upper three strips show hydrogen bonds, salt bridges and electrostatic interactions with the lattice or CTTs. The lower two show hydrophobic contacts separately for the lattice and CTTs. Each colored cell marks at least one interaction for a tau residue at the indicated time. Colors identify R1-R4, including their following linkers. Each strip runs from residue 242 at the bottom to 367 at the top. **(B)** Structures at the start, K1-K4 and the end are aligned on tubulin lattice C_α_ atoms through residue 434 and shown at the same orientation and scale. Tau repeats use the colors in A. α- and β-tubulin cores are pale green and pale blue, with CTTs in dark green and dark blue, respectively.

### Tau pull-off reveals multiple repeat-release pathways

Unbinding work depends on pulling speed as well as loading geometry. In our previous spike–ACE2 study, a 20-fold reduction in pulling speed decreased the mean drag-corrected unbinding work by approximately 43%.^37^ Here, despite the fivefold higher pulling speed used for unzipping, the sampled work values overlapped those from pull-off (Fig. 6A). This overlap motivates comparison of the release pathways, although the different speeds prevent the contribution of loading geometry from being isolated from rate dependence.

**Figure 6.**
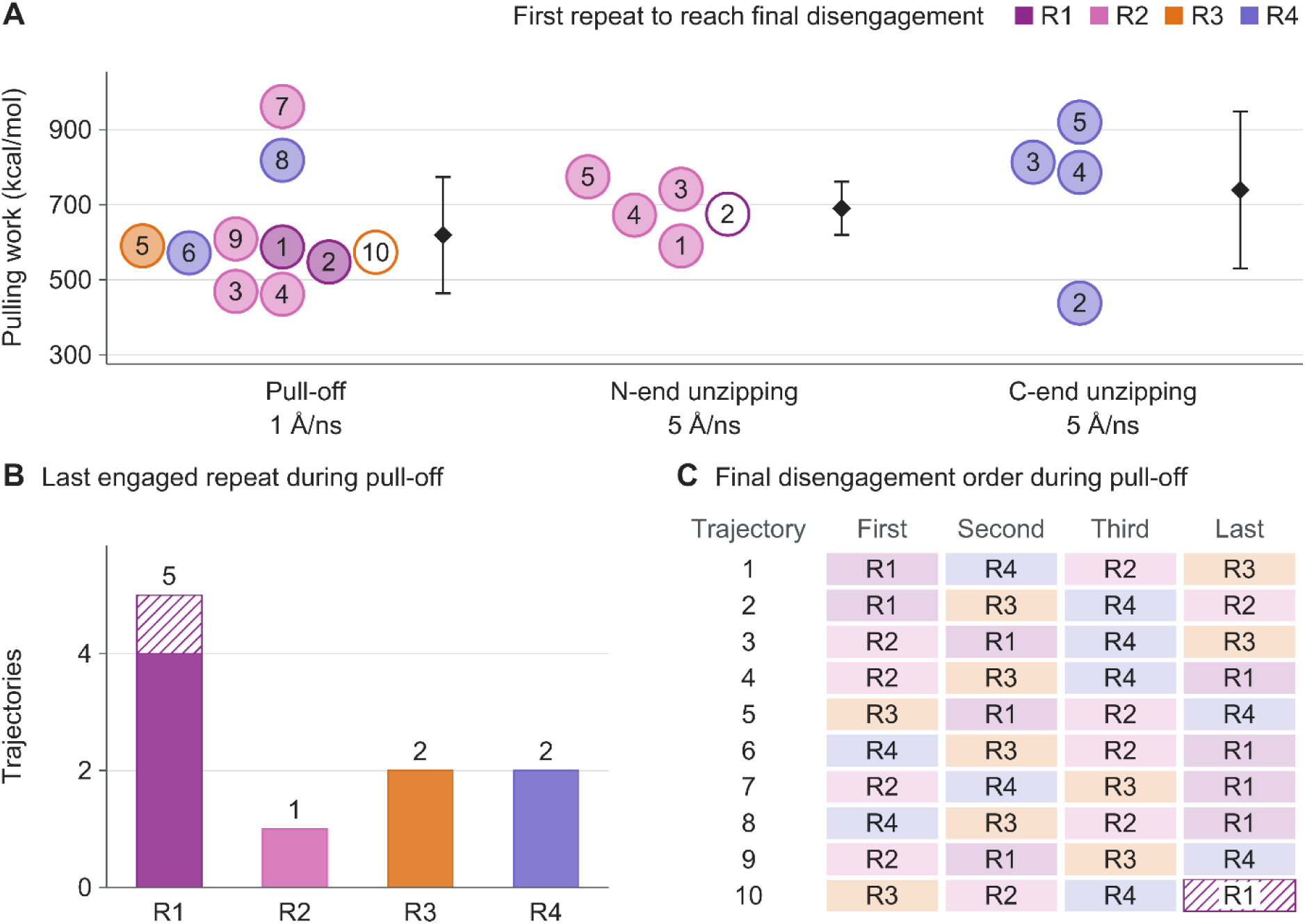
Pulling work and the order of tau repeat disengagement from the MT. **(A)** Cumulative pulling work at final sustained MTBD disengagement. Open circles show the last recorded work for trajectories that ended before MTBD disengagement. Numbers identify trajectories, and colors identify the first repeat to reach final disengagement. Diamonds and bars show mean ± sample SD for each geometry, including the open-circle values. **(B)** Counts of pull-off trajectories by last engaged repeat. **(C)** Final repeat-release order in each pull-off trajectory. Hatching in B and C marks R1 in trajectory 10, which remained engaged at the end. Whole-MT engagement includes attractive interactions with the lattice or CTTs.

We compared cumulative pulling work at final sustained disengagement from the whole MT. Tau remained engaged at the end of pull-off trajectory 10 and N-end unzipping trajectory 2, so we used the last recorded work for those trajectories. Mean work was 619 ± 155 kcal/mol for pull-off, 690 ± 71 kcal/mol for N-end unzipping and 739 ± 209 kcal/mol for C-end unzipping (mean ± SD, n = 10, 5 and 4, respectively). At the same pulling speed, C-end unzipping had a higher mean work than N-end unzipping, and their work ranges overlapped (Fig. 6A).

Initial MT lattice release during pull-off began in the C-terminal half of tau in eight of ten trajectories, five at R3 and three at R4. R1 and R2 were each the first to release in one trajectory. Including CTT interactions in the release criterion weakened this C-terminal bias, with R3 or R4 releasing first in six of ten trajectories. For example, in pull-off trajectory 3, R3 lost lattice engagement at about 9.4 ns. No attractive R3-lattice interactions were detected between that loss and its first loss of whole-MT engagement at 23.75 ns. R3 interacted with CTTs for about 12 ns during that interval. R1 lost whole-MT engagement at 20.20 ns, before R3 did. Thus, CTT interactions can keep a repeat associated with the MT after lattice release and change which repeat disengages first.

Among the nine pull-off trajectories with complete disengagement, R1 or R2 disengaged last from the lattice in seven and from the whole MT in five. In trajectory 10, R1 remained engaged at the end of the simulation (Fig. 6B).

The nine pull-off trajectories with complete disengagement followed eight distinct final repeat-release sequences, whether engagement was scored for the lattice alone or for the whole MT. Across all ten pull-off trajectories, the first repeat to reach final disengagement from the whole MT was R1 in two, R2 in four, and R3 and R4 in two each. Two trajectories followed the full R4→R3→R2→R1 sequence and none followed the reverse sequence (Fig. 6C).

During N-end unzipping, R1 was the first repeat to lose lattice engagement in all five trajectories and was also first when CTT engagement was included. R1 subsequently re-engaged in all five, first through CTT attraction alone in trajectories 1-4 and through lattice attraction alone in trajectory 5 (Fig. 7). R1 recapture delayed its final release, so R2 was the first repeat to reach final whole-MT disengagement in four of the five trajectories. C-end unzipping retained the R4→R3→R2→R1 order for both initial and final whole-MT release in all four trajectories.

**Figure 7.**
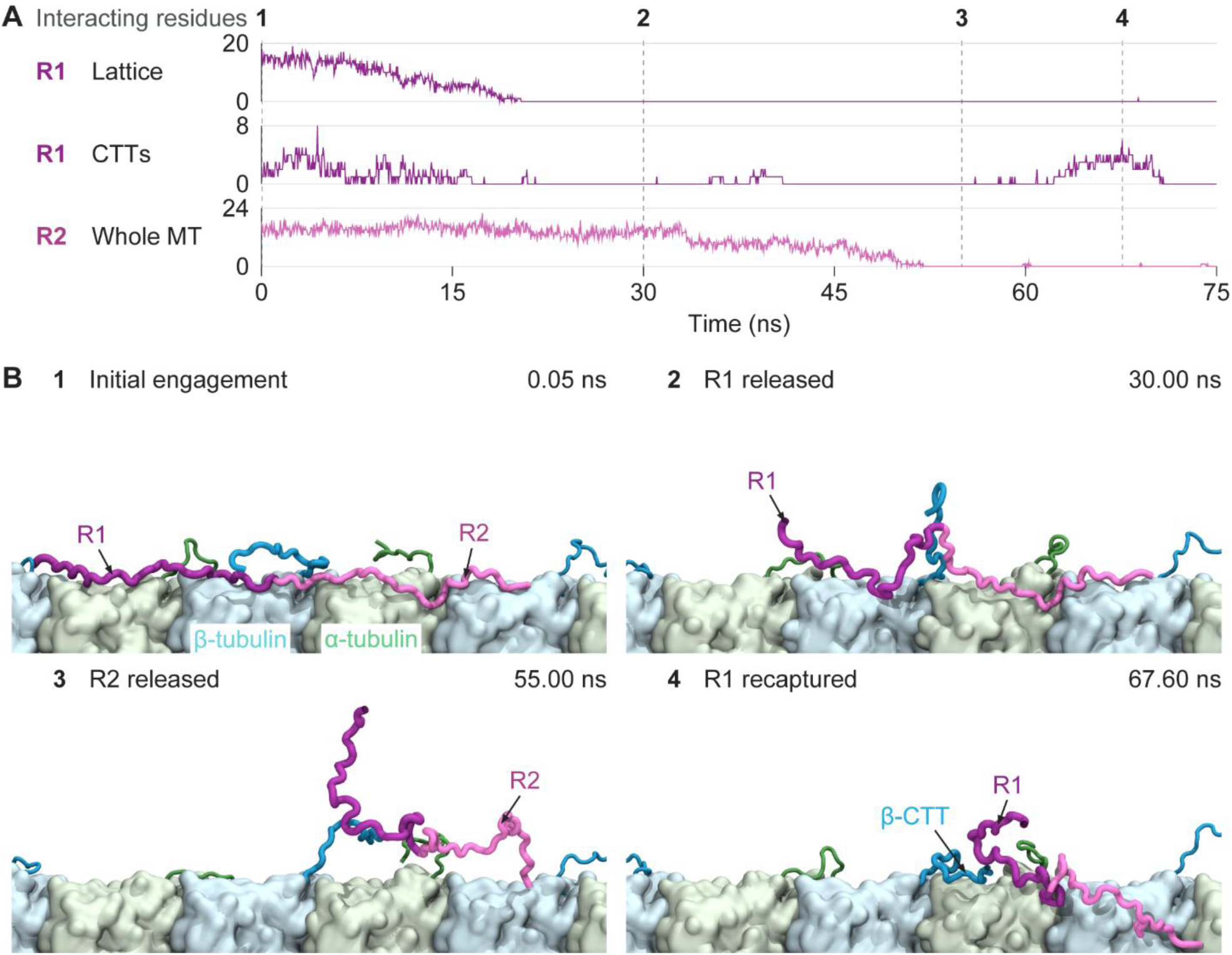
CTT-mediated recapture of R1 during N-end unzipping. **(A)** Numbers of engaged tau residues in trajectory 4, shown separately for R1 contacts with the lattice and CTTs and for R2 contacts with the whole MT. The lower R1 count is plotted at the five lattice and seven CTT time points where the bounds differed by one residue. Numbered guides locate the views in B. **(B)** Views aligned to the same lattice segment at a common scale show initial engagement (1), R1 released while R2 remains engaged (2), both repeats disengaged (3), and R1 recaptured by a β-CTT (4). The numbers of MT-engaged residues (R1, R2) are (18, 14), (0, 17), (0, 0), and (6, 0), respectively.

Trajectories that began lattice release at R3 or R4 accumulated 580 ± 110 kcal/mol (n = 8), compared with 774 ± 265 kcal/mol for the two trajectories that began at R1 or R2. When we grouped trajectories by the first repeat to lose whole-MT engagement, mean work was nearly identical for release beginning at R3 or R4 (618 ± 100 kcal/mol, n = 6) and at R1 or R2 (620 ± 235 kcal/mol, n = 4).

Collectively, the release orders raise the possibility that tau preferentially begins unzipping from the lattice at R3 or R4 during pull-off. CTT engagement and repeat recapture could change the order in which repeats ultimately left the MT.

N-end unzipping illustrates why initial and final release orders must be distinguished. R1 initially released first from the lattice in all five trajectories and was also first when CTT engagement was included. All five subsequently showed R1 re-engagement: through CTT attraction in trajectories 1–4 and renewed lattice attraction in trajectory 5. R2 consequently preceded R1 in the final release order in four trajectories. This reflects R1 recapture after initial release. The adaptive selection also included CTT-associated tau residues. C-end unzipping, by comparison, retained the R4→R3→R2→R1 initial and final release order in all four trajectories when lattice and CTT engagement were considered together.

Trajectories that began lattice release at R3 or R4 accumulated 580 ± 110 kcal/mol (n = 8), compared with 774 ± 265 kcal/mol for the two trajectories that began at R1 or R2 (Table S2). When we considered lattice and CTT engagement together, mean work was similar whether release began at R3 or R4 (618 ± 100 kcal/mol, n = 6) or at R1 or R2 (620 ± 235 kcal/mol, n = 4). Only two trajectories began lattice release at R1 or R2 in pull-off simulations, and C-end unzipping required a higher mean work than N-end unzipping. Collectively, these comparisons raise the possibility that tau preferentially unzips from its C-terminal end.

### CTTs resist tau release during and after lattice disengagement

Comparing trajectories with R4 first in the final release order provided further support for the role of CTTs in resisting tau unbinding. Across pull-off and C-end unzipping, two of these trajectories had lower work values (438 and 572 kcal/mol), whereas the other four accumulated 786-920 kcal/mol (Fig. 6A). R4-CTT interactions were rare in the lower-work C-end unzipping trajectory and less extensive in the lower-work pull-off trajectory, with means of about 0.2 and 0.4 interacting R4 residues per sample, respectively, compared with 1.1–2.4 in the four higher-work trajectories (up to about an order of magnitude above the lower-work C-end unzipping mean). This pattern supports a contribution of R4–CTT interactions to resistance during release. R4 never met the CTT engagement criterion in pull-off trajectory 1 and averaged fewer than one CTT-engaged residue in trajectories 3 and 4, the two lowest-work pull-off cases (Fig. 6A). Across the nine pull-off trajectories with confirmed whole-MTBD disengagement, a greater mean number of R4 residues engaged with CTTs up to disengagement was associated with higher work (Spearman ρ = 0.58–0.70 across the possible rankings). CTT attraction elsewhere on tau could remain frequent even when R4 engagement was limited, highlighting the importance of the location and extent of CTT attraction.

Even when no attractive lattice interactions were detected, tau retained attractive CTT interactions in seven trajectories (five pull-off, one N-end unzipping and one C-end unzipping). Pulling work increased overall across these periods in each trajectory (Fig. 8A). CTT engagement also outlasted final lattice release in five of ten pull-off trajectories. Final CTT disengagement followed 37.5-125 ns later, during which a further 13–116 kcal/mol of pulling work accumulated. At the repeat level, CTT attraction could outlast local lattice engagement in all four repeats.

**Figure 8.**
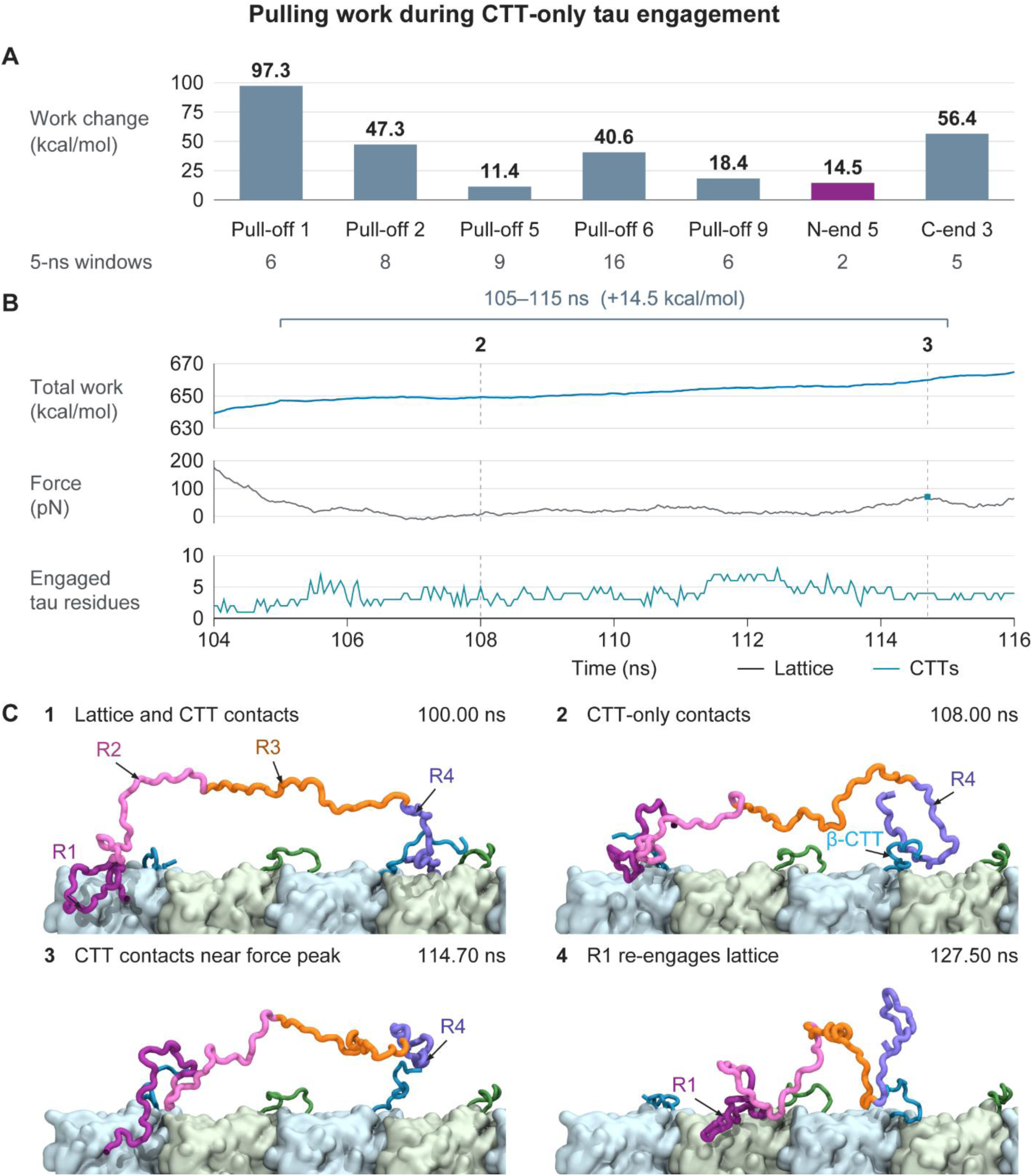
Pulling work during CTT-only tau engagement. **(A)** Bars sum the changes in total pulling work across qualifying windows within each trajectory. Complete, non-overlapping 5-ns windows up to the work endpoint qualified if attractive tau–CTT interactions were detected in ≥50% of samples and no attractive tau–lattice interaction was detected. Window counts appear below the bars. **(B)** Total pulling work, 1-ns moving mean force, and counts of distinct tau residues engaging the lattice or CTTs during N-end unzipping trajectory 5 (purple in A). The bracket marks 105–115 ns (+14.5 kcal/mol). Guides locate views 2 and 3 in C. **(C)** Matched views show R4 engaging the lattice and CTTs (1), R4 engaging only the CTTs (2 and 3), and R1 re-engaging the lattice (4). The numbers of tau residues engaging the whole MT are 6, 5, 4, and 2, respectively.

CTTs also supported recapture across all four repeats. CTT engagement could be followed by renewed lattice interactions in the same repeat (Fig. 7A) or a different repeat. For example, in N-end unzipping trajectory 5, R4 retained CTT interactions after lattice release, and R1 subsequently regained lattice interactions (Fig. 8B,C). Using the same 50% engagement criterion over trailing 5-ns windows and counting only the first return of each repeat in each trajectory, we identified 37 re-engagement events across 16 of the 19 trajectories. In 16 of the 37 returns, the repeat re-engaged through attractive CTT interactions alone. Eleven additional return windows contained both attractive CTT and lattice interactions, whereas 10 contained lattice interactions alone. Thus, CTT attraction was present in 27 of the 37 first-return windows. In two of the 10 cases in which the first return involved only lattice interactions, the same repeat later re-engaged through CTTs alone. Together, these observations show that CTTs can help maintain tau–MT association by retaining partially released regions near the lattice and recapturing disengaged repeats.

### Tubulin CTTs help partially detached tau reattach to the lattice

The SMD simulations showed that tubulin CTTs can remain engaged with tau as it peels away from the MT lattice. We next asked whether this engagement helps tau return to the lattice once the pulling force is removed. We selected six tau conformations with varying degrees of detachment from the MT lattice, two from each pulling geometry, and initiated matched unbiased MD simulations with the CTTs present or removed. In both CTT conditions, tau initially contacted the lattice through R2–R4 in system 1, R2 and R4 in system 2, R4 alone in systems 3 and 4, and R1 alone in system 5, while system 6 began fully detached from the lattice. To measure how much lattice engagement tau regained, we compared the number of attractive tau–lattice residue pairs in each starting frame with the mean over the final 5 ns common to the two trajectories (Fig. 10A).

CTTs consistently interacted with tau across the range of starting conformations. Tau began with 0–20 attractive lattice pairs in the six systems with CTTs, yet at least one attractive tau–CTT interaction was present for 95–100% of the sampled simulation time in each system (Fig. 10B). In system 6, tau initially formed two salt bridges with the CTTs and had no lattice interactions. Tau remained engaged with the CTTs, averaging 3.6 attractive tau–CTT pairs over the 18.25 ns before its first attractive lattice interaction. In the paired system 6 simulation without CTTs, no attractive lattice interaction was detected over 60 ns (Fig. 10A,C).

With CTTs present, tau gained attractive lattice interactions in all six systems, with gains of 11–20 residue pairs relative to the starting conformations. Without CTTs, the number of attractive lattice pairs increased in systems 1–4, decreased slightly in system 5, and remained at zero in system 6 (Fig. 10A). System 4 gained about 16 attractive lattice pairs with CTTs and six without them. In system 5, tau gained about 12 lattice pairs with CTTs but lost about two without them. After 51.25 ns of simulation in system 5, R1 remained attached to the lattice both with and without CTTs. R2 was 2.6 Å from the lattice with CTTs present and 32.9 Å away with CTTs removed (Fig. 10C).

Systems 4–6 also showed greater recovery with CTTs when we counted attractive interactions across the whole MT (Fig. 11C) and when we restricted the lattice analysis to salt bridges and hydrogen bonds. Together, the unbinding and rebinding simulations suggest that CTTs help keep partially released tau near the MT surface. By continuing to engage tau as its lattice interactions are lost, the tails can help it form new lattice interactions as it reattaches.

## DISCUSSION AND CONCLUSION

Tau can lose its attractive contacts with the MT lattice and still remain attached to the MT through the CTTs of tubulin. This distinction helps explain how a protein that binds in an extended register along a protofilament can rearrange its contacts without leaving the surface. By following tau’s four-repeat MTBD and the neighboring tubulin CTTs together, we could trace what happened to individual repeats as they lifted away from the lattice. A displaced repeat could remain within reach of tubulin through a CTT contact, and lattice engagement could resume either at that repeat or elsewhere along the same tau molecule.

Cryo-EM structures show that tau repeats R1 and R2 bind lengthwise along the outer surface of a protofilament and make similar contacts where neighboring tubulin dimers meet.^21^ In our equilibrium simulations, all four sampled conformations retained the extended R1–R4 footprint, yet the individual repeats differed in how they occupied it (Figs. 2 and 3). R2 was the least mobile repeat and reused several lattice anchors across conformations. R4 was the most mobile and still formed frequently occupied attractive lattice contacts in every conformation. R4 Lys353, for example, formed a salt bridge with α-tubulin Glu433 in one conformation and with α-tubulin Asp392 in another. R4 can thus contribute to binding from several positions, each with a different set of lattice partners. Together, these observations show that tau’s MTBD maintains a stable overall binding register on the lattice while remaining flexible enough to sample discrete bound substates.

The CTTs add a second interface with different structural requirements. Earlier atomistic ensembles identified contacts between tubulin tails and the more weakly ordered regions of bound tau.^26,28^ We likewise observed neighboring α- and β-tubulin CTTs crossing the solvent-exposed face of the MTBD, sometimes with more than one tail spanning tau at the same time (Fig. 4). The participating tails and their partners on tau varied among conformations. Salt bridges linked acidic CTT residues to basic tau residues, and α-tubulin Val440 formed hydrophobic contacts with Ile297 in R2 and Leu325 in R3. The CTTs can thus maintain a multivalent interface across tau’s repeats and linkers as individual residue pairs change. This helps explain how mobile CTTs can retain tau even though their contacts are poorly resolved in a cryo-EM average.

The *in-silico* pulling trajectories show how tau can lose its lattice anchors before it disengages from the MT. Tau peeled away in steps, and the order in which repeats first released could differ from the order in which they finally disengaged. In all five N-end unzipping trajectories, R1 was the first repeat to lose whole-MT engagement and subsequently re-engaged tubulin. R1 first returned through CTTs alone in four trajectories and through the lattice alone in the fifth (Fig. 7). In each of the seven trajectories, the net change in pulling work across CTT-only periods was positive (Fig. 8A), consistent with CTTs contributing to mechanical resistance late in release. The work reflects the response of the entire complex to the imposed load.

Removing the pulling force allowed us to examine what that residual association could mean for rebinding. Across six starting conformations with varying degrees of detachment, tau gained attractive lattice residue pairs in every simulation with CTTs. Without CTTs, four systems gained pairs, one lost pairs, and one remained disengaged (Fig. 9). The four gains show that the lattice itself can support recovery when tau starts nearby. The initially lattice-detached conformation in system 6 revealed an additional route. Tau began with two salt bridges to the CTTs and remained engaged with them over the 18.25 ns preceding its first attractive lattice interaction. From the same starting conformation without CTTs, tau formed no detectable attractive lattice interaction over 60 ns. In this pair, the tails provided a connection to the MT throughout the interval between loss and recovery of lattice engagement.

**Figure 9.**
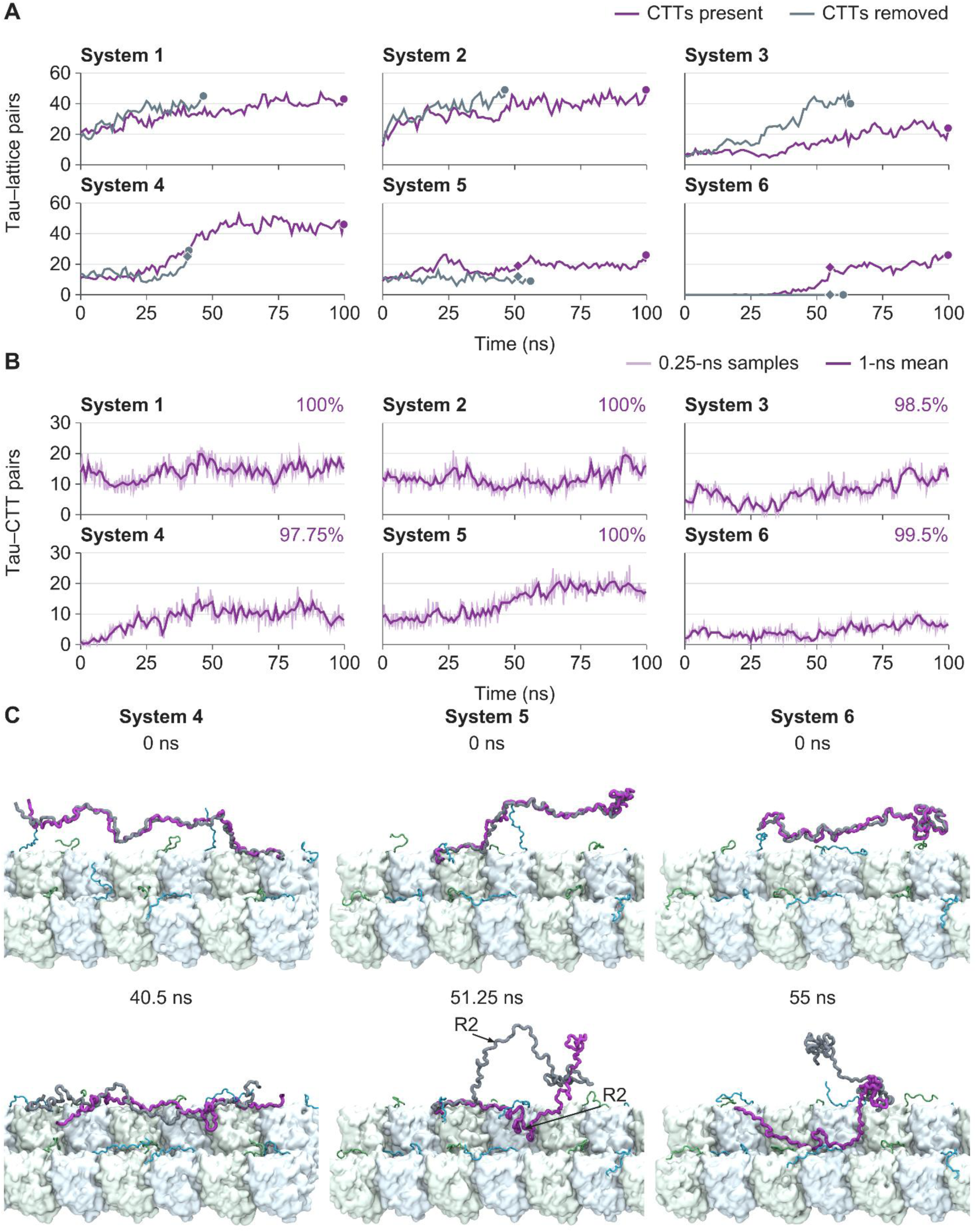
Tau re-engagement with the microtubule lattice. **(A)** Attractive tau–lattice residue pairs in six matched systems with CTTs present (purple) or removed (gray). Traces show the initial count followed by 1-ns means. Circles mark final sampled counts, and diamonds mark the later structures in C. Lattice counts include tubulin residues through 434 present in each construct. **(B)** Attractive tau–CTT residue pairs with CTTs present. Light and dark traces show 0.25-ns samples and 1-ns means, respectively. Percentages indicate the share of sampled simulation time with at least one attractive tau–CTT pair. In A and B, each residue pair was counted once per sample. **(C)** Initial and later tau conformations for systems 4–6 are superimposed on two neighboring protofilaments at a common orientation and scale. Tau colors match A. Green and blue show α- and β-CTTs. Arrows identify R2 in system 5 at 51.25 ns.

Our atomistic simulations show that tubulin CTTs can keep tau near the MT surface even after it loses its attractive lattice contacts and can help partially detached tau rebind to the lattice. Through these effects on retention and reattachment, the tubulin code could influence the MAP code by changing how long tau occupies a given lattice site, even if its preferred binding register stays the same. Tubulin polyglutamylation was shown to increase the affinity of full-length tau for MTs in vitro. Tubulin polyglutamylation differentially regulates microtubule-interacting proteins.^16^ Our simulations with unmodified CTTs identify local reattachment as a step at which their chemistry could matter. Sequence differences among tubulin isotypes or post-translational modifications could alter CTT reach or charge and, in turn, the chance that a displaced repeat remains close enough to bind the lattice again. Tau-rich regions of an MT can impede kinesin movement.^23^ If tethering prolongs local occupancy by full-length tau, it could also influence when a segment of the track becomes available to a passing motor. This mechanism also suggests testing whether CTTs help other MAPs or motors reattach after partial release.

Together, our findings support a two-layer model of tau–MT association. The ordered tubulin lattice defines where tau’s four repeats bind and how they align along the protofilament, while the disordered CTTs act as E-hooks that can retain tau at the MT surface as its repeats peel away under load. Even after tau lost its attractive lattice contacts, it could remain tethered to the MT through the CTTs. When the pulling force was removed, the tethered MTBD formed a new attractive lattice contact, showing how tau can release its lattice anchors and bind again without leaving the MT (Fig. 10).

**Figure 10.**
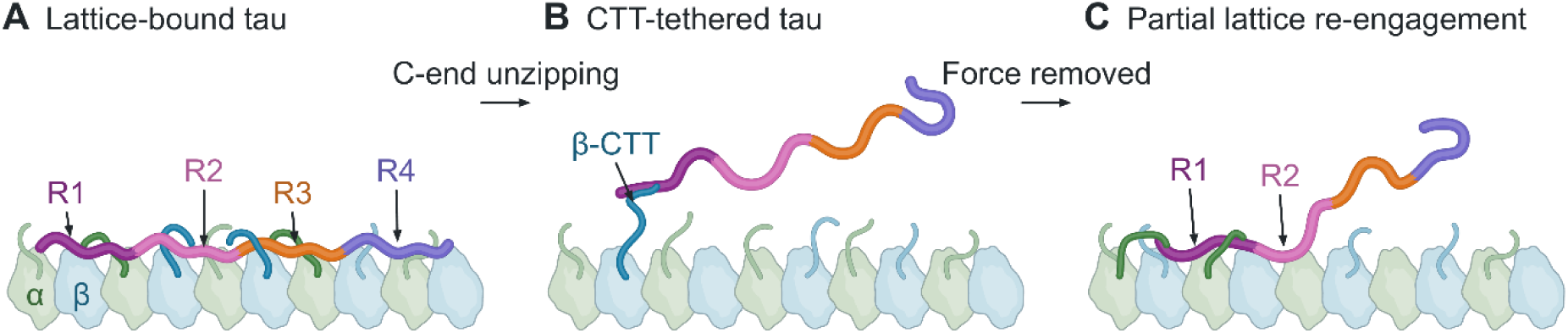
Proposed mechanism of CTT-mediated tethering and lattice re-engagement of tau. **(A)** In the bound conformation used for C-end unzipping, tau repeats R1–R4 extend along a protofilament and contact the ordered tubulin lattice. **(B)** As tau peels away under load, a tubulin CTT can keep it near the MT surface. At the start of the system 6 rebinding simulation, R1 Arg242 contacted a β-tubulin CTT even though tau had no attractive lattice interactions. **(C)** After force removal, tau regained lattice contacts through R1 and R2. R3 and R4 extend away from the lattice in the state shown. R1–R4 are purple, pink, orange, and blue-violet. The α- and β-tubulin cores are pale green and pale blue, and their CTTs are green and blue, respectively.

## MATERIALS AND METHODS

### Model construction of the tau MTBD–microtubule complex

The tau MTBD–MT model was built from available cryo-EM-derived tau–MT repeat templates.^21^ Experimentally resolved R1 and R2 fragments (PDB 6CVJ and 6CVN, respectively) were used as lattice-register anchors. R3 and R4 were modeled using R2 as a template, and unresolved inter-repeat segments were connected using Molefacture in VMD^35^ to generate a continuous R1–R4 chain (R242–G367). The resulting tau chain was locally minimized to remove steric clashes while preserving the cryo-EM-derived binding register.

The tau–MT cryo-EM model (PDB 6CVN)^21^ contained a resolved tau R2 fragment and three tubulin subunits arranged β–α–β along one protofilament. Its tubulin coordinates were used to build the simulated MT lattice segment, which contained two adjacent protofilaments, each comprising five αβ-tubulin heterodimers, for a total of ten dimers and twenty tubulin subunits. The MT lattice contained GTP bound to α-tubulin and GDP bound to β-tubulin. The missing CTT segments V440–Y451 in α-tubulin and D437–A455 in β-tubulin were modeled de novo. Tau and tubulin were modeled without phosphorylation and the tubulin CTTs were unmodified. The final coordinates were inspected in VMD^35^ before solvation and simulation.

### System preparation and equilibrium MD simulations

All simulations were performed in explicit solvent using NAMD 3.^29^ Protein interactions were described with the CHARMM36 all-atom additive force field,^38^ and water was modeled with TIP3P. ^39^ The tau–MT complex was solvated in a rectangular periodic water box with at least 20 Å between the solute and the box boundary. Ions were added to neutralize the system and to reach 150 mM KCl and 10 mM MgCl₂.

Long-range electrostatics were calculated using particle-mesh Ewald. Van der Waals interactions were treated with a 12 Å cutoff and a 10 Å switching distance. Bonds involving hydrogen atoms were constrained using SHAKE/RATTLE-type constraints, allowing an integration time step of 2 fs. Temperature was maintained at 310 K using Langevin dynamics with a damping coefficient of 1 ps⁻¹, and pressure was maintained at 1 atm using a Nosé–Hoover Langevin piston.

Systems were minimized and equilibrated in stages, first relaxing solvent and ions around restrained proteins for 10 ns and then gradually releasing restraints on tau and the CTTs. During production, tau and the modeled CTTs were unrestrained, whereas the tubulin core was harmonically restrained to preserve the lattice geometry of this finite MT segment. Five independent 1-μs production simulations were performed with distinct initial velocity seeds.

### Covariance-based interaction mapping

Dynamically coupled tau–tubulin interaction sites were identified using our covariance-based interaction-mapping workflow.^31^ Correlated and anticorrelated motions were used to identify candidate attractive (stabilizing binding) and repulsive (destabilizing binding) interactions, respectively, followed by chemical and geometric classification. Normalized covariance was calculated from tau and tubulin C_α_ positional fluctuations in a common lattice reference frame. For tau residue i and tubulin residue j,

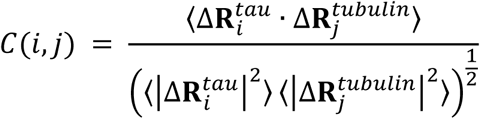

where ΔR is the displacement from the trajectory-averaged position and angle brackets denote averaging over trajectory frames. Candidate pairs were retained when the distance between their time-averaged C_α_ positions was ≤11 Å for positively correlated pairs or ≤13 Å for negatively correlated pairs.

We identified salt bridges when the mass-weighted centers of selected acidic and basic side-chain groups were ≤6 Å apart.^40^ We classified a residue pair as forming a hydrophobic interaction when the minimum distance between selected side-chain atoms was ≤8 Å and no shared water was detected. A water molecule was considered shared if its oxygen was within 4.5 Å of at least one selected atom in each residue. Negative-covariance candidates were classified as like-charge repulsive pairs or polarity-mismatch pairs between aliphatic and charged side chains.^31^ Hydrogen bonds were identified in both donor directions using 3.5 Å donor–acceptor distance cutoff and the script’s 120°.^41^ Each residue pair was counted once per frame, and acidic–basic side-chain pairs were excluded from the hydrogen-bond list to avoid duplicating salt bridges.

Pooled pair occupancies were calculated as the percentage of analyzed frames across the five equilibrium trajectories in which each pair satisfied its interaction criterion. For each sampled binding state of MT-bound tau (S1–S4), covariance was calculated from the trajectory frames assigned^33^ to the corresponding free-energy basin (Fig. 2A). All interaction classifications and occupancy calculations were performed using in-house scripts.

### Principal component and conformational-basin analysis

Principal component analysis (PCA) was used to characterize the dominant conformations sampled by lattice-bound tau. Tau C_α_ coordinates from the five equilibrium trajectories were pooled in a common reference frame defined by the two adjacent protofilaments, retaining tau motion relative to the MT lattice. The covariance matrix of tau positional fluctuations was diagonalized to obtain the principal components.

Trajectory frames were projected onto the first two principal components. Two-dimensional probability distributions in PC1–PC2 space were converted to relative free-energy surfaces using Boltzmann inversion: ^42^

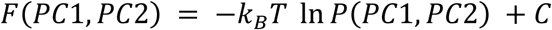

where P(PC1, PC2) is the normalized probability density, k_B_ is the Boltzmann constant, T is the simulation temperature, and C is an arbitrary constant. Populated regions were identified around local free-energy minima. Representative conformations S1–S4 were selected as the sampled structures closest in tau C_α_ RMSD to the average structure within each selected region.

Root-mean-square deviations (RMSDs) described structural differences between representative conformations, and residue-resolved root-mean-square fluctuations (RMSFs) described mobility within individual trajectories. The reported equilibrium repeat-core RMSF means used residues 242–269, 274–300, 305–331 and 336–363 for R1–R4, respectively. Repeat-core means were calculated within each simulation and summarized as mean ± SD across the five simulations.

### Steered molecular dynamics simulations

Tau unbinding was probed using constant-velocity SMD as an in-silico force-spectroscopy approach.^43^ Pull-off applied force to the C_α_ atoms of all eligible bound tau residues, whereas N-end and C-end unzipping targeted the C_α_ atoms of the five eligible residues nearest the selected end of the MTBD. We analyzed ten pull-off, five N-end and four C-end trajectories; one additional C-end trajectory was excluded because of structural deformation.

A virtual harmonic spring with a force constant of 100 kcal·mol⁻¹·Å⁻² connected a dummy atom to the center of mass of the steered atoms. The dummy atom moved along a vector normal to the tau–MT interface at 1 Å/ns for pull-off or 5 Å/ns for N-end and C-end unzipping. The higher unzipping speed was used to cover the greater total pulling distance required for terminal peeling.

The steered group was checked every 5 ns. When an atom in the group moved beyond 12 Å from the MT, steering was reassigned to eligible tau residues remaining within this distance of tubulin, including its CTTs. The terminal protocols followed the five eligible residues nearest the selected end as the bound segment changed. Detached segments were no longer directly loaded after reassignment and could rearrange and re-engage.

Pulling work was calculated by integrating the signed force along the prescribed pulling displacement ξ, using force output saved every 20 integration steps (40 fs):

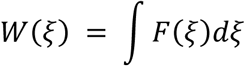

Negative force values were retained. Displayed force profiles used a centered 1-ns moving mean, whereas work was integrated from the unsmoothed force. Candidate work knees marked changes in the cumulative-work slope and were used as waypoints for examining interaction loss, re-engagement and load redistribution. Work comparisons characterized nonequilibrium release pathways and mechanical resistance under each loading protocol.

